# Mechanical regulation and mechanical response of astrocyte under inflammation

**DOI:** 10.64898/2026.12.09.772777

**Authors:** Miao Huang, Ahmadreza Kashefi, Calla Litteken, Rayyan Hashim, Elijah Berger, M. Taher A. Saif

## Abstract

Forces generated by astrocytes may remodel the surrounding extracellular matrix (ECM) and thereby influence neuronal function. Yet how inflammation alters astrocyte contractility, and how ECM stiffness and contractility shape astrocyte reactivity, remain unclear. Here, we investigated these questions using primary human astrocytes cultured on substrates of varying stiffness and in three-dimensional collagen gels. Increasing substrate stiffness increased cell spreading and glial fibrillary acidic protein (GFAP) expression in both untreated and transforming growth factor-β (TGF-β)-treated astrocytes. In TGF-β-treated cells, complement component 3 (C3) expression increased with substrate stiffness and decreased with pharmacological inhibition of contractility. In three-dimensional collagen gels, astrocytes exposed to conditioned medium from activated microglia generated greater tension than untreated controls. Astrocytes also left persistent deformations in compliant substrates after migrating away. Calcium dynamics did not differ significantly among groups. These findings show that matrix stiffness and contractility shape the astrocyte response to TGF-β and that microglia-derived signals can increase astrocyte-generated tension. Together, they raise the possibility that inflammation alters the mechanical environment experienced by nearby neurons through changes in astrocyte force generation and matrix remodeling.

## Introduction

Astrocytes are essential glial cells that play diverse roles in maintaining central nervous system function.

In homeostasis state, astrocytes contribute to (1) the balance of extracellular potassium, glutamate and neurotransmitter [1]; (2) metabolic coupling with neurons through lactate and lipid exchange [2, 3]; and (3) neurovascular coupling and maintenance of the blood-brain barrier [4, 5]. During injury, disease and inflammation, astrocytes undergo reactive astrogliosis [6]. The reactive astrocytes are characterized by proliferation, morphological changes and molecular markers [6, 7]. Acute activation of astrocytes can be protective, as astrocytes form glial scar that limits the spread of damage and helps restore tissue integrity [7]. Some reactive astrocytes can be neurotoxic [8]. After vascular injury, astrocytes can deposit extracellular matrix components that inhibit neurite outgrowth [9]. Astrocyte scar formation can also support axon regeneration in some settings [10].

The chemical responses of reactive astrocyte have been extensively studied. Under injury and inflammation state, astrocytes respond to blood-derived signals after barrier disruption and to factors released by activated microglia [8, 9]. For example, LPS-activated microglia secrets Il-1α, TNF and C1q and induce neurotoxic reactive astrocytes characterized by enhanced expression of C3 [8]. In mouse models of ischemic stroke, reactive astrocytes upregulate S100a10, and a subset of astrocytes near the infarct proliferates [6, 11]. Understanding of the chemically activated astrocytes has motivated preclinical development of therapies targeting or using astrocytes [12]. In preclinical ischemic stroke models, AST-004, an adenosine A1/A3 receptor agonist, reduced infarct size in mice and rats [13] and reduced lesion growth and volume in nonhuman primates [14].

How does extracellular mechanics regulates astrocyte function have limited study. Mechanical signals also change during development, inflammation and diseases, in addition to the chemical signals [15, 16, 17]. The mechanically regulated astrocyte activity is less studied especially in human cells, but some sparse evidence exists. GFAP expression is widely used to indicate the reactive state of astrocyte. Rodent astrocytes show enhanced GFAP expression on softer 2D polyacrylamide substrates and in softer 3D collagen–alginate gels. The 3D study used gels spanning approximately 40 Pa to 1 kPa [18, 19]. On 2D substrates of 1, 4 and 11 kPa, human astrocytes showed greater contractility on stiffer substrates [20]. Rodent astrocytes cultured on 10 kPa gels showed increased spreading area and more processes compared with cells on 100 Pa gels [21]. A separate study reported increases in inflammatory markers on stiffer substrates [22]. These results indicate that astrocyte reactivity is regulated by ECM stiffness and the trend might differ at different range of stiffness.

In this study, we investigated two questions. First, since brain tissue stiffness varies during aging, disease and inflammation, is inflammation-induced astrocyte activation mediated by tissue stiffness? Second, does cellular contractility of astrocyte change under inflammation? Understanding the mechanical response and regulation of astrocyte activation may facilitate the development of new strategies targeting astrocytes in brain disease and chronic inflammation. Mechanical stimulus may be applied to temporally keep the reactive astrocyte in neurotrophic state for a short period and revert it to normal astrocyte without chronic activation and neurotoxic effect.

## Result

### 1. Human astrocytes show mechanosensitivity to ECM stiffness

Before we investigate the mechanical regulation of activated astrocytes, we establish the mechanosensitivity of primary human astrocytes in physiological state to ECM stiffness. We quantify expression of GFAP and spreading area of astrocytes on various ECM stiffness (2D) from 0.5 kPa (mimicking TBI-induced glial scar) to 1 kPa (physiological stiffness) and 10 kPa (mimicking ischemic stroke, Alzheimer disease and meningioma). Both spreading area and GFAP expression show significant increase with 2D substrate stiffness (Figure 1A–C). To test whether reactive astrocyte is still sensitive to ECM stiffness, we activated astrocyte by TGF-β to mimic the TGF-β secreted by disrupted blood-brain barrier and measure the GFAP and spreading area on various ECM stiffness. Both spreading area and GFAP expression in reactive astrocyte show significant increase with 2D substrate stiffness (Figure 1D–F). Interestingly, we found that TGF-β activates astrocyte towards neurotoxic state which exhibits expression of C3. C3 is secreted by reactive astrocytes during inflammation to label the infected tissue and neuron dendrites. Labeled tissue and dendrites will be pruned by microglia. Next, we test whether the activation of astrocyte is related to mechanics.

**Figure 1.**
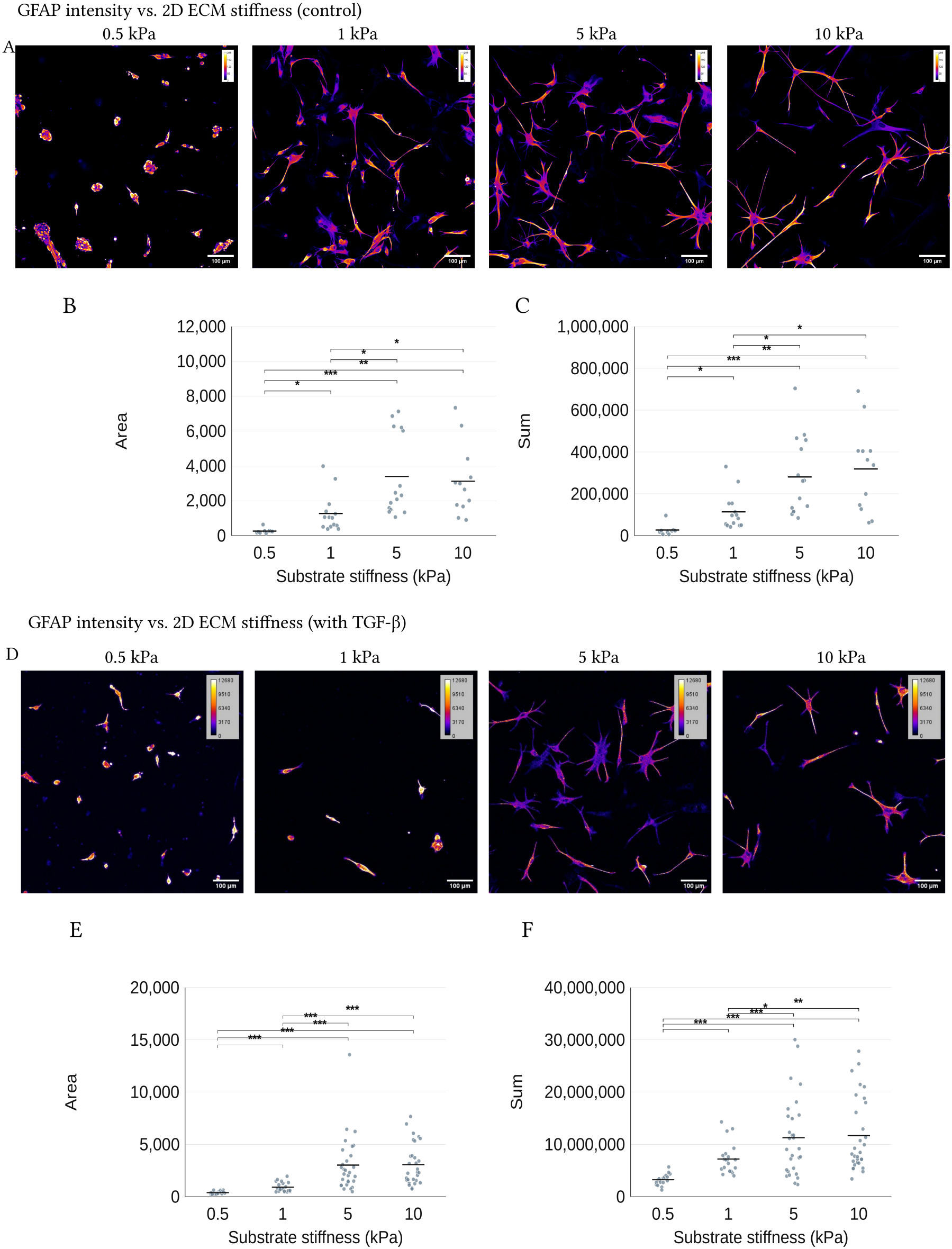
Substrate stiffness and GFAP in primary human astrocytes. (A–C) Untreated cells. (D–F) TGF-β-treated cells. A and D show representative GFAP images. B and E show cell area, and C and F show summed GFAP signal.

### 2. ECM stiffness and cellular contractility regulate the activation level of astrocyte under inflammation cytokine

Mechanics have been shown to regulate the response of different cell types to chemical signals. We hypothesize that mechanics mediate the activation of astrocyte under inflammation cytokine. First, to test whether extracellular mechanics regulates astrocyte activation, we activate astrocytes on 2D substrate with various ECM stiffness and measure the expression level of the activation marker C3. The C3 expression level increases significantly with the ECM stiffness (Figure 2A–B), indicating tissue stiffening facilitates the activation of astrocyte under inflammation. Second, to test whether intracellular mechanics regulates astrocyte activation, we activate astrocytes on 2D glass substrate with increasing dosage of pharmaceutical inhibitor of contractility Blebbistatin. Cells cultured on glass at GPa scale stiffness should exhibit high level of cellular contractility. The expression level of C3 significantly decreases with increasing concentration of blebbistatin (Figure 2C–D). This indicates that cellular contractility also facilitates the activation of astrocyte under inflammation.

**Figure 2.**
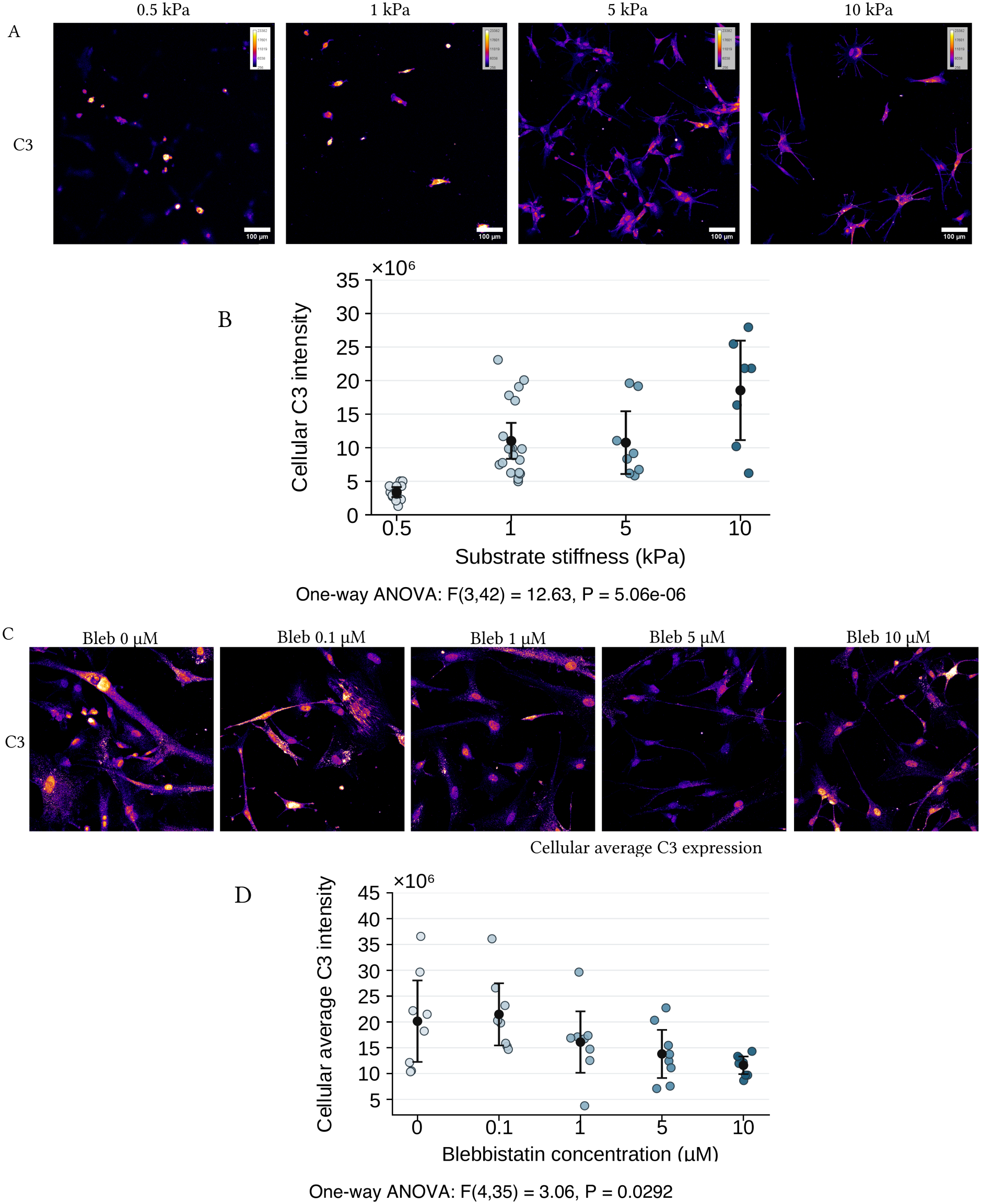
C3 expression in TGF-β-treated astrocytes as a function of substrate stiffness and contractility inhibition. (A, B) Representative C3 images and field-level quantification across substrate stiffnesses. (C, D) Representative images and corresponding C3 quantification across blebbistatin concentrations.

### 3. Contractility increases when astrocytes are chemically activated

While biochemical changes in reactive astrocytes have been well documented, mechanical changes in reactive astrocytes are still under investigation. Next, we investigate whether the cellular contractility of astrocyte is altered during inflammation. Based on the observation that glial scar forms a dense barrier at the injury and inflamed region of brain, we hypothesize that contractility increases when activated by inflammatory cytokine. To mimic the 3D environment of brain tissue, we culture astrocyte in 2 mg/mL 3D collagen gel which represents physiological stiffness (less than 1 kPa). Using PDMS-based force sensors, we measure the tissue scale tension of the astrocyte-laden collagen gel with and without activation (Figure 3A). To induce activation of astrocyte under inflammation, we used conditioned medium collected from LPS-activated human microglia. Physiological astrocytes show significantly lower force generation (7.92 μN) than activated astrocyte (12.62 μN) (*p*=0.03) (Figure 3B, Supplemental Videos 1 and 2). Combined with the results that contractility facilitates the activation of astrocyte, this result indicates that contractility is not merely a gate that determines whether astrocyte is activated by inflammatory cytokine. Instead, the increased contractility may actively increase the activation of astrocyte with the effect of different cytokines.

**Figure 3.**
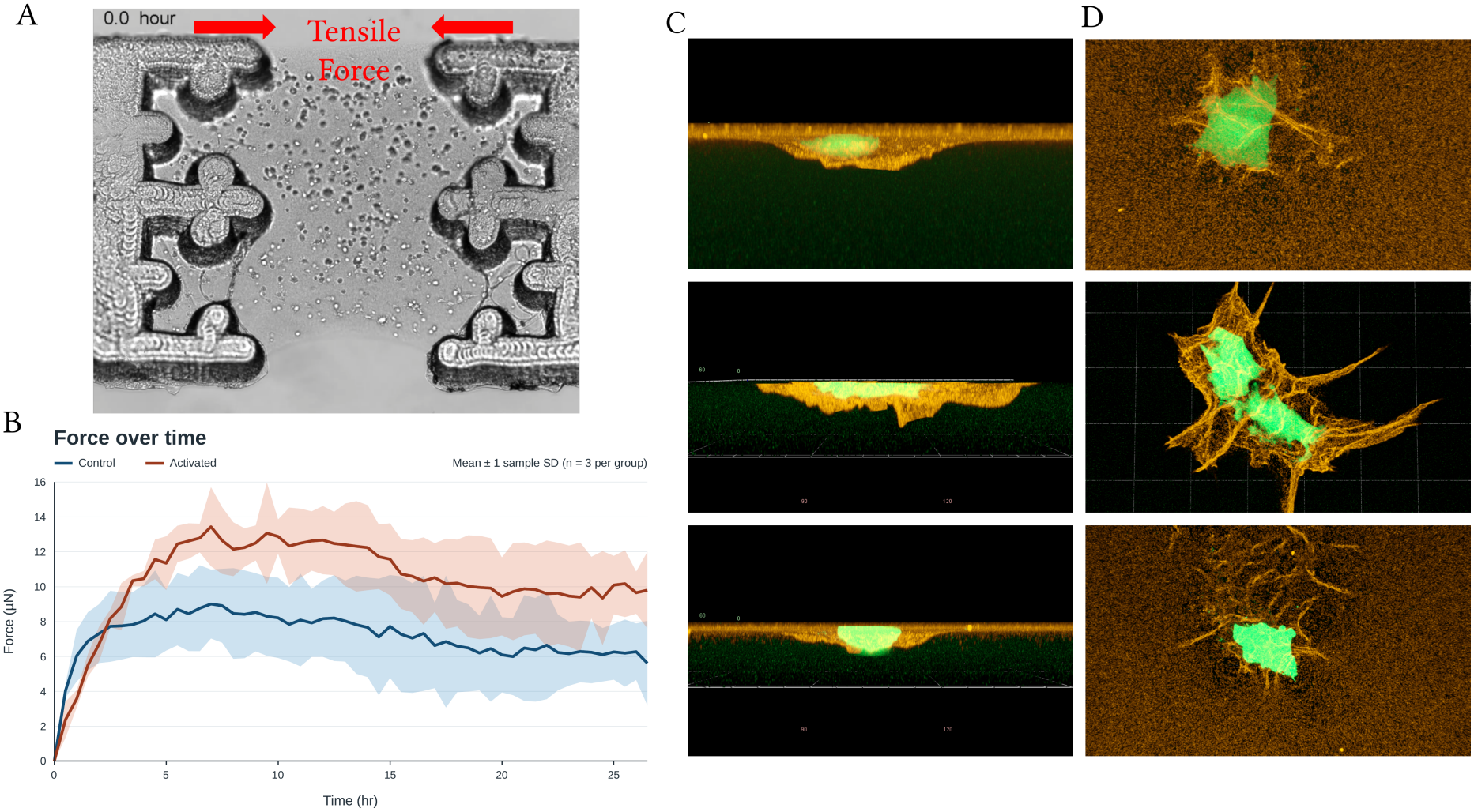
Astrocyte-generated tension and matrix deformation. (A) Collagen construct and force measurement setup. (B) Tension over time in control and activated astrocyte constructs. (C, D) Side and top views of astrocytes and the surrounding PA gel, respectively.

### 4. Reactive Astrocytes can permanently remodel ECM with brain stiffness

Biochemical effect of the increased contractility of astrocyte has been shown in the activation process. We next investigate whether the activated astrocyte can remodel the ECM mechanically. Surprisingly, we observed that astrocyte can induce permanent deformation of 2D PA gel. Astrocytes locally indented the PA gel surface, producing a small, localized depression. PA gel with stiffness ranging from 0.1 kPa to 1 kPa shows the concave surface even when astrocyte migrates out of the indentation (Figure 3C–D and Supplementary Videos 3–4). This indicates that the deformation is plastic. We also observed that migrating astrocyte left a permanent trace on the trajectory of the migration (Supplementary Videos 3–4). The trace was shown by fluorescent beads embedded below the surface of the PA gel which indicates permeant remodeling of the ECM.

### 5. Contractility does not regulate calcium activities in activated astrocyte

Next, we ask whether increased contractility of activated astrocyte have any downstream biochemical effect. A previous study showed that conditioned medium from LPS-activated microglia induces astrocyte reactivity, an effect reproduced by combined treatment with IL-1α, TNF, and C1q [8]. Based on the RNA sequencing data from the published dataset on human iPSC-derived astrocytes treated with IL-1α, TNF, and C1q [23], we identify several mechanics-related genes showing significant change in transcription (Figure 4A). Chi and colleagues showed that astrocytic Piezo1 mediated mechanically evoked calcium responses and ATP release [24]. We examined calcium dynamics in three groups: untreated astrocytes, astrocytes exposed to microglia-conditioned medium, and conditioned-medium-treated astrocytes receiving contractility inhibition. Time-lapse imaging with a fluorescent calcium indicator was used to quantify event frequency, peak amplitude, duration, rise time, and decay time. Duration was measured at half-maximum and between the rising and falling 10% amplitude thresholds. Rise and decay times were measured between 10–90% and 90–10% of peak amplitude, respectively (Figure 4B–C).

**Figure 4.**
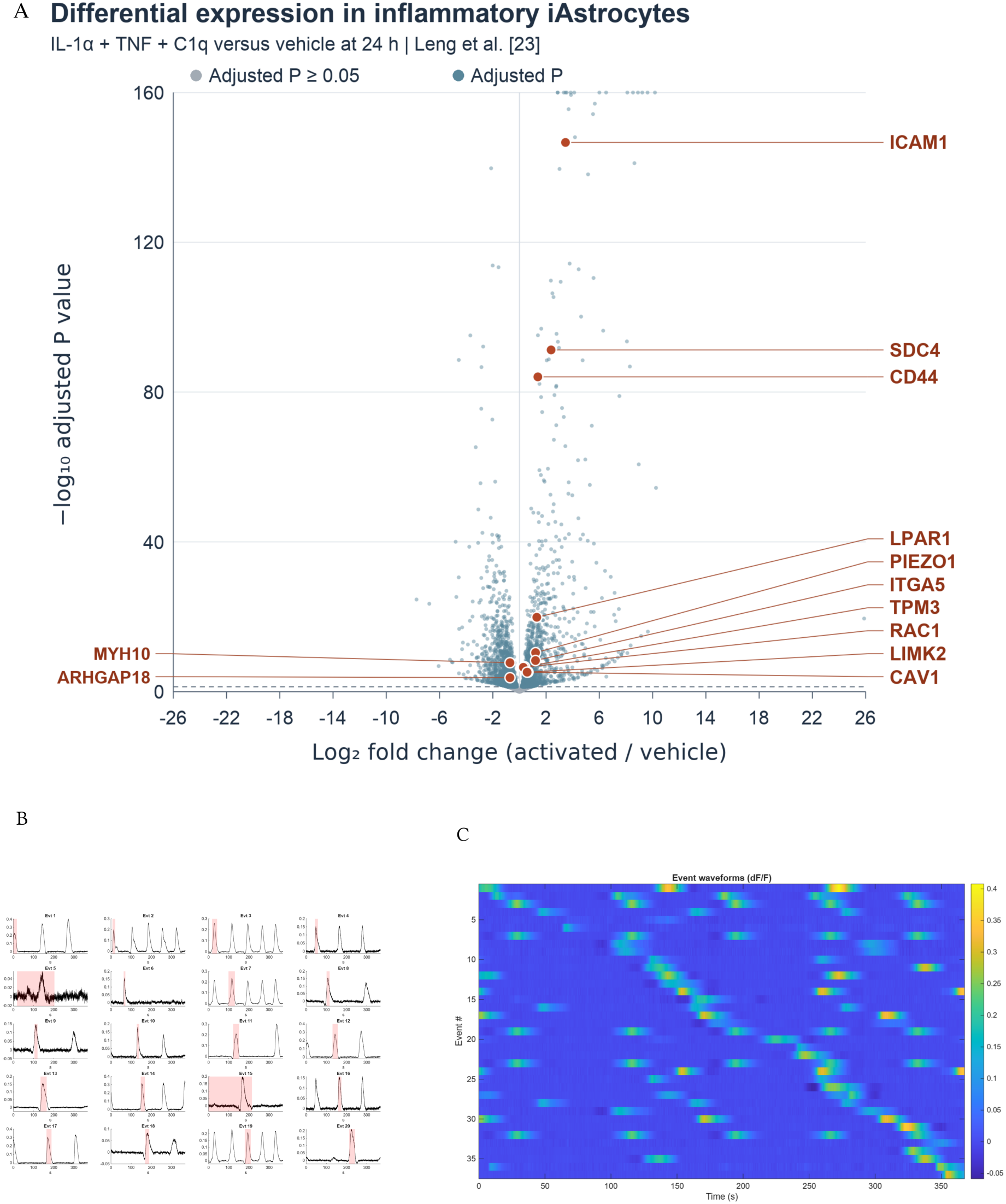
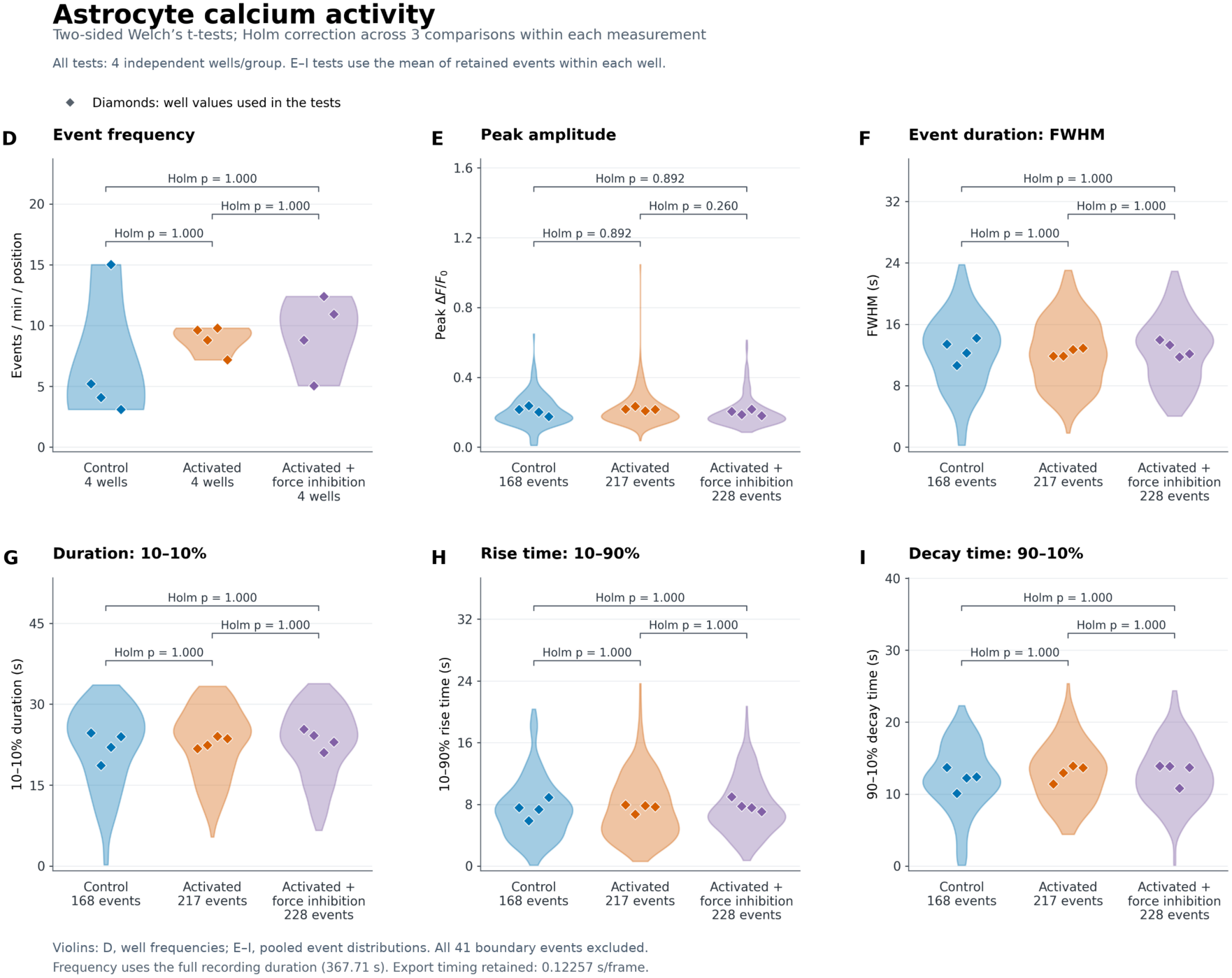
Transcriptional responses and calcium activity in inflammatory astrocytes. (A) Differential expression in cytokine-treated human iPSC-derived astrocytes using published data [23]. (B) Representative calcium-event traces. (C) Heatmap of calcium-event waveforms. (D–I) Event frequency, peak amplitude, full width at half maximum, duration between the 10% amplitude thresholds, rise time, and decay time across experimental groups.

No statistically significant differences were detected among groups for the measured parameters (Figure 4D–I). This data do not provide evidence of altered calcium-event dynamics under the tested conditions.

## Discussion

Our findings show that mechanics can shape the inflammatory response of human astrocytes and that inflammatory cues can change astrocyte force generation.

Relating the stiffness of an in vitro substrate to the mechanical environment sensed by an astrocyte in vivo requires attention to spatial scale and measurement method. Atomic force microscopy (AFM) uses local indentation to probe a small region of tissue in micro scale, whereas magnetic resonance elastography (MRE) estimates mechanical properties over larger volumes in millimeter scale. For example, in multiple sclerosis, MRE has detected a decrease in cerebral viscoelasticity [25], while AFM has identified significant stiffening within some lesions, associated with increased ECM deposition [17]. These findings suggest that regional stiffness measurements may not resolve mechanically distinct cellular microenvironments. Therefore, the softened or stiffened tissue reported by low resolution method may not reflect the mechanical environment that astrocytes really sense.

We used TGF-β as a defined stimulus in the stiffness and contractility experiments because it promotes matrix production by fibroblasts and has been implicated in astrocyte responses associated with glial scar formation [9, 26]. This approach allowed us to ask how mechanics influences the response to one scar-associated cue. In vivo, astrocytes encounter multiple cytokines and other signals whose concentrations and timing change as inflammation progresses [27, 28]. Whether those cues act together to strengthen or weaken the effect of stiffness on reactivity remains unknown. A next step is to vary substrate stiffness and contractility during exposure to activated microglia-conditioned medium and determine whether the resulting reactive responses show the same mechanical dependence as the TGF-β-induced C3 response.

The persistent deformations observed on 2D PA gels motivate a test of matrix remodeling in 3D. PA gels reveal lasting changes in substrate geometry, while the 3D force assay measures tension in the collagen construct. Whether astrocytes exposed to microglia-conditioned medium also reorganize or deposit matrix in 3D, and whether those changes increase local stiffness, remain open questions. If activated astrocytes stiffen the surrounding matrix and that stiffening enhances their response to inflammatory cues, the two processes could form a positive feedback loop. Measuring local stiffness, matrix architecture, and reactivity over time in the same 3D cultures would help test this possibility.

## Conclusion

In this study, we first showed mechanical stiffness regulates the inflammation-induced activation of astrocyte. Both physiological and reactive astrocyte are sensitivity to ECM stiffness. Reactive astrocytes express more neurotoxic C3 when cultured on stiffer substrate or exhibit higher contractile force. Second, we showed the mechanical response of astrocyte to inflammation. Microglia-conditioned medium increased tension of astrocyte in 3D collagen tissue. Treated astrocytes also produced persistent deformation of soft PA substrates. However, astrocytic calcium activity shows no significant differences after microglia-conditioned medium treatment or contractility inhibition. Our results establish that, under inflammation, mechanical environment mediates the activation of astrocyte and astrocyte exhibits altered cellular contractility which may mechanically remodel the surrounding ECM.

## Materials and Methods

### Cells and substrates

Primary human astrocytes were obtained from ScienCell Research Laboratories, and HMC3 human microglia were obtained from ATCC. Astrocytes were cultured on polyacrylamide (PA) gels from Matrigel. Conditioned medium is collected from LPS-stimulated (10 ng/mL) HMC3 microglia for 24 hours after washing with PBS.

### Immunofluorescence

Astrocytes were immunostained for GFAP and complement component 3 (C3) and imaged by confocal microscopy. Cells are fixed by 4% PFA and permeabilized by 0.1% TritonX-100 Primary antibody and secondary antibody were diluted at 1:500 and 1:2000, respectively.

### 3D contractile force

Tension in astrocyte-laden collagen gels was measured over time using PDMS-based force sensors adapted from Emon et al. [29]

### Calcium imaging

Astrocytes were loaded with Calbryte 520 and imaged by time-lapse confocal microscopy

## Supporting information

Supplemental Video 1, control astrocyte contractility

Supplemental Video 2, activated astrocyte contractility

Supplemental Video 3, activated astrocyte remodel PA gel 1

Supplemental Video 4, activated astrocyte remodel PA gel 2

